# Modulation of host Myc enhances interspecies chimerism and cardiac complementation via cell competition

**DOI:** 10.64898/2026.12.07.771819

**Authors:** Paula Barlabé, Adrià Valero-Cabeza, Marta Moya-Jódar, Carolina Barreda, Gloria Abizanda, Elena Iglesias, Manuel María Mazo Vega, Sonia Heras, Francisco Alberto García-Vázquez, Ana Pérez-Ruiz, Gianluca Amadei, Graziano Martello, Hideki Masaki, Hiromitsu Nakauchi, Felipe Prósper, Giulia Coppiello, Xabier L. Aranguren

## Abstract

Interspecies chimera formation is severely limited by interspecies barriers that impair the survival and integration of donor pluripotent stem cells (PSCs) within the developing host embryo, thereby restricting the efficiency of organ generation through blastocyst complementation. Here, we sought to overcome this limitation by targeting cell competition, a developmental quality-control mechanism that selectively eliminates less fit cells through direct cell-cell interactions and induced cell death during early embryogenesis. We provide evidence for a central role of *Myc*-mediated cell competition in the interspecies elimination of human and rat PSCs (h- and rPSCs) from the mouse host. By genetically modulating *Myc* levels in the host embryo, we increased the contribution of human induced PSCs (hiPSCs) with enhanced fitness and resistance to apoptosis to E9.5 mouse chimeric embryos. Moreover, the host embryo’s *Myc* manipulation alone markedly enhanced rPSCs contribution to mouse embryos and significantly improved the efficiency of rat-mouse cardiac blastocyst complementation. Collectively, our findings identify *Myc-*driven cell competition as a critical barrier to interspecies chimerism and demonstrate that its modulation represents an effective strategy to enhance blastocyst complementation. These results establish a conceptual framework for improving interspecies organogenesis and may facilitate the future generation of humanized organs in livestock species by combining donor cells and host embryo manipulations.

## INTRODUCTION

Interspecies blastocyst complementation is an extraordinarily promising approach to provide alternative sources of organs for transplantation, as well as to create novel humanized animal models for biomedical research. This method relies on the colonization of a genetically engineered, organ-disabled host embryo by donor pluripotent stem cells (PSCs). Importantly, to achieve blastocyst complementation, a sufficient number of donor-derived progenitor cells must be in place to replenish the empty developmental niche. This is achieved in proportion to the capacity of microinjected cells to colonize the embryo. Therefore, only chimeras exceeding a certain chimerism threshold, which might be different for different organs, can be complemented^1^. In the case of human-animal chimeras, despite applying optimized strategies to enhance interspecies chimerism, the colonization efficiency of human induced PSCs (hiPSCs) is suboptimal to obtain fully complemented organs^2–4^. Indeed, human-animal chimerism is hindered by different interspecies barriers, such as uncoupled developmental stages^5–8^, differences in growth and developmental pace^9,10^, incompatible ligand-receptors^11^, innate immunity^12,13^ and cell competition^14^.

Cell competition is an endogenous mechanism of cell quality control and homeostasis that takes place during development and in adult tissues^15–18^. Drosophila studies have shown that differences in *dMyc* expression^19,20^ determine winner and loser cell behavior, thus establishing the role of *Myc* in cell competition. Several studies subsequently showed that cell competition is conserved in mammalian embryos, identifying differential *Myc* expression as a driver of cell competition during mouse peri-gastrulation, approximately at embryonic day 6 (E6.0). In this context, cells with higher *Myc* levels become winner cells, whereas neighboring cells with lower *Myc* expression are recognized as less fit and are eliminated by apoptosis^15,21,22^. Moreover, modulation of *Myc* levels in mouse epiblast cells can force a shift in cell selection *in vivo*^15^. Recently, *in vitro* co-culture of primed PSCs from different species has emerged as an effective model for studying interspecies cell competition. Using this approach, Zheng et al. demonstrated that the NF-κB pathway is a critical mediator of loser cell fate in the xenogeneic context, promoting the transcriptional and apoptotic responses that eliminate less-fit cells^14^, similarly to what was previously reported in Drosophila embryos^23^. Accordingly, genetic inactivation of upstream genes *TP53* and *MYD88*, and of the P65 core component of the NF-κB complex, significantly increased the contribution of hPSCs to early mouse embryos, similarly to the pro-survival gene *BCL2* overexpression^14^. Given that apoptotic elimination is a defining feature of loser cell fate, several groups have sought to enhance interspecies chimerism by genetically suppressing apoptosis. In particular, the overexpression of *BCL2*, either alone^2,24^ or in combination with *MYCN*^4,25^ or *MYCL*^26^, and the overexpression of *BMI1*^27^, as well as the genetic inactivation of the pro-apoptotic regulator *TP53*^3,28^, have been shown to enhance hPSCs’ contribution in interspecies chimeras. Importantly, these studies have focused primarily on genetically enhancing donor cell fitness/resistance to apoptosis.

Here, we adopted a fundamentally different strategy by modulating the competitive landscape of the host embryo rather than the donor cells. By using *Myc*-deficient host embryos, we sought to reduce the intrinsic competitive advantage of host epiblast cells. This approach was sufficient to substantially enhance interspecies cell contribution and cardiac complementation efficiency in the rat–mouse setting, and its combination with induced *MYCL* and *BCL2L1* overexpression in hiPSCs significantly enhanced human cell contribution in mouse embryos at E9.5. Not only this method provides an alternative strategy to enhance interspecies chimerism by harnessing cell competition but also establishes proof-of-principle that lowering host-cell fitness may represent a complementary route to enhance donor-cell contribution while preserving the genetic integrity of the donor cells.

## RESULTS

### *Myc* is not involved in hiPSCs elimination in the pre-implantation mouse embryo

To study the role of *Myc* in interspecies cell competition, we performed human-mouse chimera experiments perturbing *Myc* levels in the host mouse embryos. For that, we crossed *Myc^+/-^* mice to obtain 25% *Myc^+/+^;* 50% *Myc^+/-^;* 25% *Myc^-/-^* host embryos for microinjection. As cell competition is a selection process active at both pre-implantation^29^ and post-implantation stages^15^, first, we assessed the effect of host embryos’ *Myc* modulation on the human contribution at the pre-implantation stage. E2.5 mouse embryos derived from *Myc^+/-^* mice crosses were microinjected with 10 naïve TdTomato hiPSCs and cultured *in vitro* for 72 h, until late-blastocyst stage. Human cells were counted in individual embryos and subsequently, embryos were genotyped for *Myc,* revealing no significant change in the human cell number between genotypes (Figure 1A, B). However, when we analyzed hiPSC contribution in WT mouse pre-implantation embryos in a time course we detected an early elimination of microinjected cells (10 cells/embryo), already visible at 24 h post-injection (h.p.i.) (Figure 1 C, D), in line with the presence of a cell-selection mechanism against exogenous cells in the early epiblast^30^. Comparing control embryos with embryos treated with the pan-caspase inhibitor Z-VAD-FMK, we observed a significant increase of human cell contribution in treated embryos at 24, 48 and 72 h.p.i., revealing a role of induced cell death in this process (Figure 1 C, D).

**Figure 1:**
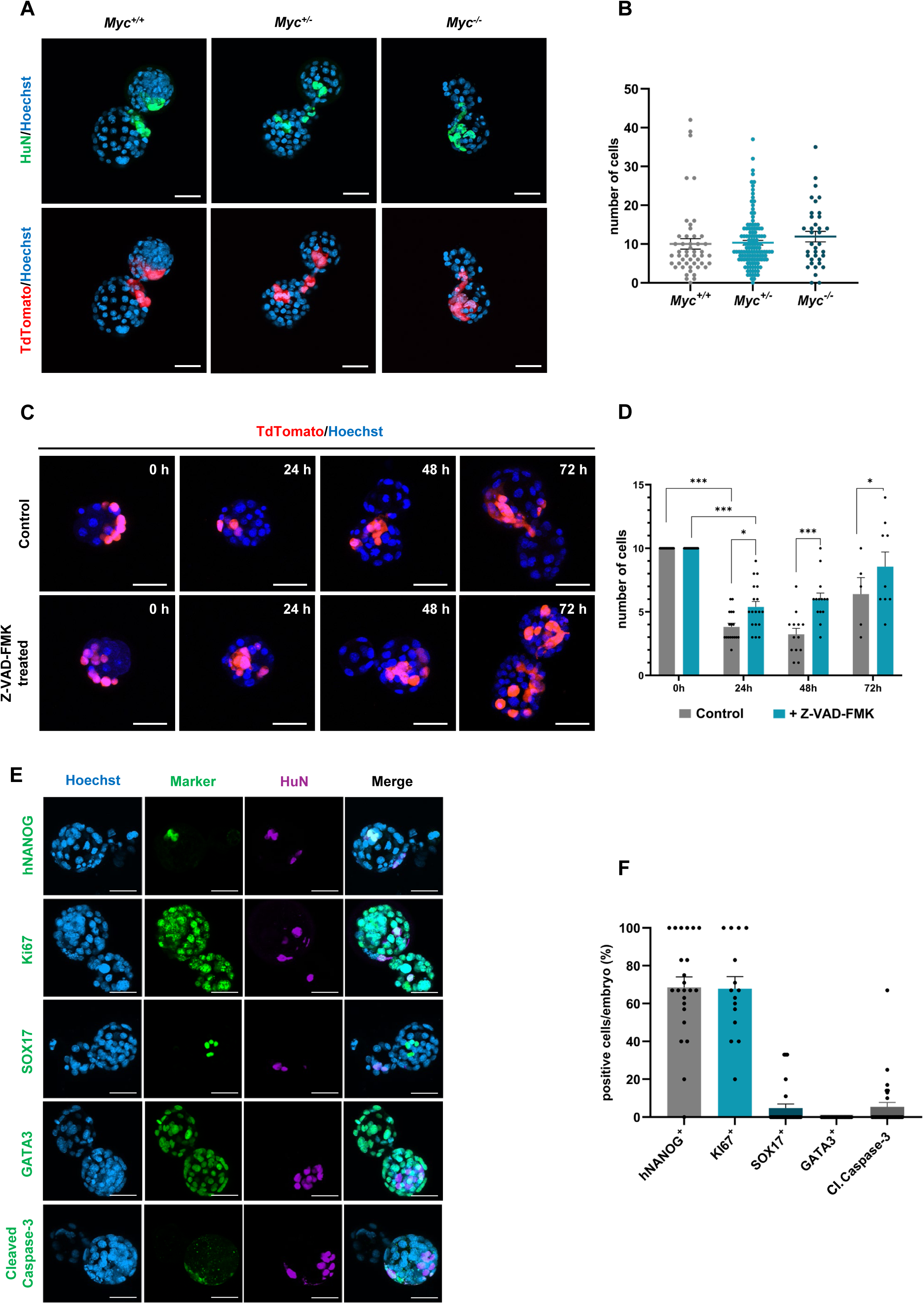
Human cell chimerism in mouse preimplantation embryos. **A.** Representative orthogonal projection of confocal stacks of *Myc*^+/+^, *Myc*^+/-^, and *Myc*^-/-^ mouse embryos injected at E2.5 with TdTomato naïve hiPSCs and analyzed 72 h.p.i. Embryos were stained with an anti-human nuclei (HuN) antibody (green, upper panels) and imaged for hiPSCs TdTomato fluorescence (red, lower panels). The two markers show consistent patterns of human cell distribution. Nuclei were counterstained with Hoechst (blue). Scale bar: 50 µm. **B.** Quantification of hiPSCs in mouse embryos with different *Myc* genotypes 72 h.p.i. *Myc*^+/+^ (*n* = 49), *Myc*^+/-^ (*n* = 125), and *Myc*^-/-^ (*n* = 36) embryos. Data are shown as mean ± SEM. **C.** Representative orthogonal projection of confocal stacks of mouse WT embryos injected at E2.5 with TdTomato naïve hiPSCs and analyzed at 24-48 and 72 h.p.i., comparing Control (upper panels) and Z-VAD-FMK treated embryos (lower panels). TdTomato fluorescence in red, nuclear Hoechst in blue. Scale bar: 50 µm. **D.** Quantification of hiPSCs at 24-48 and 72 h.p.i. in Control and Z-VAD-FMK treated embryos. Data are shown as mean ± SEM. *n* = 5-18 embryos/time point. * p value <0.05, *** p value <0.001. **E.** Representative immunofluorescence in chimeric blastocysts at 48 h.p.i.: hNANOG, Ki67, SOX17, GATA3 and Cleaved Caspase-3 (shown in green) and Human nuclei (HuN, shown in purple). Nuclei were counterstained with Hoechst (shown in blue). Scale bar: 50 µm. **F.** Quantification of hiPSCs positive for the stained markers in chimeric embryos. hNANOG (*n* = 24), Ki67 (*n* = 15), SOX17 (*n* = 27), GATA3 (*n* = 22) and Cleaved Caspase-3 (*n* = 30). Data are shown as mean ± SEM.

Next, we studied the status of naive hiPSCs colonizing the wild type (WT) mouse embryo at 48 h.p.i. by staining chimeric embryos for pluripotency, trans-differentiation, proliferation and apoptotic markers (Figure 1E). Most of the integrated cells were pluripotent (69 ± 6% NANOG^+^) and proliferative (68 ± 6% Ki67^+^), while only a small percentage of them differentiated to primitive endoderm and none to trophectoderm (5 ± 2% SOX17^+^ and 0 ± 0% GATA3^+^ expression, respectively). Furthermore, only about 6 ± 2% of the human cells were in apoptosis as measured by Cleaved Caspase-3 staining (Figure 1F).

Altogether, these results indicate that an early mechanism of hiPSC selection operates after their introduction into the mouse embryo; this mechanism operates partially through apoptosis, while it may involve other elimination or cell death mechanisms. Lowering *Myc* expression in the host embryo does not diminish the proportion of hiPSCs eliminated at this time point, suggesting that *Myc* does not play a central role in this process. Finally, the hiPSCs that successfully engraft retain the capacity to proliferate, with the majority maintaining pluripotency.

### *Myc* drives human-mouse cell competition at the primed state

To monitor the fate of hiPSCs in the developing mouse embryo, we cultured microinjected WT embryos *in vitro*, up to the egg cylinder stage equivalent to E6.5 (∼ E6.5) developmental stage, as described in^31^, and photographed individual embryos daily starting from ∼E3.5 (Figure 2A). We observed that at ∼E3.5 and ∼E4.5, most of the embryos contained human cells (90.5%). However, the proportion of chimeric embryos progressively declined at later developmental stages, decreasing to 60.0% at ∼E5.5 and 31.6% at ∼E6.5 (p value <0.0001) (Figure 2A, B). Moreover, ∼E6.5 chimeric embryos contained a lower number of human cells compared to ∼E3.5 and ∼E4.5 chimeras. At ∼ E6.5, embryos that retained human cells contained an average of 12.0 ± 3.7 hiPSCs, of which 55.1% ± 0.1 were OCT4^+^ (Figure 2C, D). Mouse embryonic development between E5.5 and E6.5 corresponds to the peri-gastrulation/gastrulation stage, a window in which *Myc*-driven cell competition has been extensively described^15,21,22,32^.

**Figure 2:**
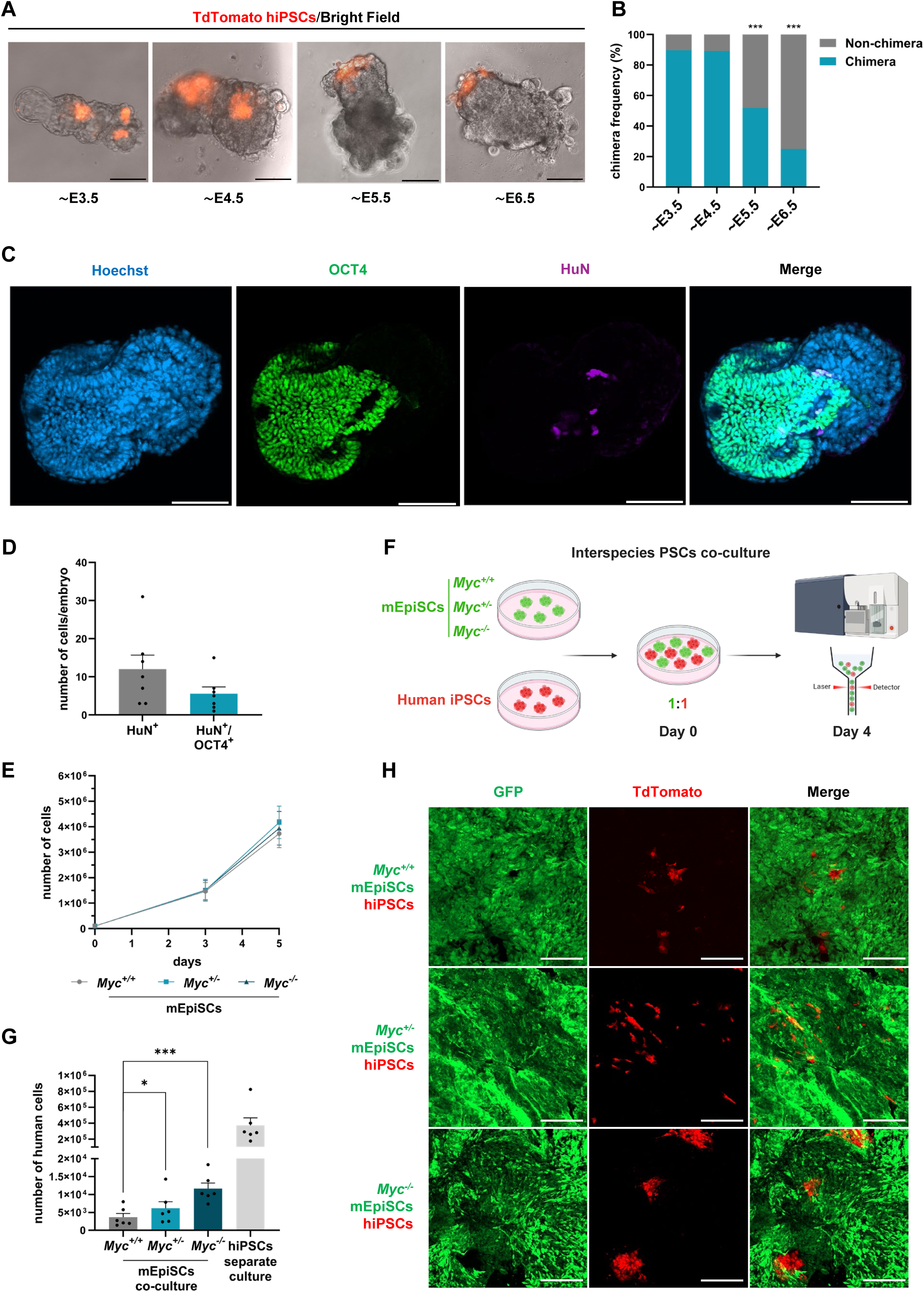
Human cell chimerism in mouse post-implantation embryos and *in vitro* human-mouse cell competition. **A.** Representative bright field/fluorescence composite images of an *in vitro* developed chimeric embryo at different developmental stages. TdTomato hiPSCs are shown in red. Scale bar: 50 μm. **B.** Quantification of chimera frequency across 4 developmental stages of *in vitro* cultured embryos. ∼E3.5 *(n* = 21), ∼E4.5 (*n* =21), ∼E5.5 (*n* =20) and ∼E6.5 (*n* =19) embryos. Data are shown as percentages (%). *** p value <0.001 vs E3.5. **C.** Representative orthogonal projections of confocal stacks of OCT4 immunofluorescence (shown in green) and Human nuclei (HuN, shown in purple) in an ∼E6.5 *in vitro* developed chimeric embryo. Scale bar: 50 μm. **D.** Quantification of hiPSCs number (HuN^+^) and OCT4^+^ hiPSCs in ∼E6.5 *in vitro* developed chimeric embryos (*n* = 7). Scale bar: 50 μm. Data are shown as mean ± SEM. **E.** Growth curve of separate cultures of *Myc^+/+^*, *Myc^+/-^* and *Myc^-/-^* mEpiSCs (*n* = 4). Data are shown as mean ± SEM. **F.** Schematic overview of primed hiPSCs and mEpiSCs co-culture experimental design. **G.** Quantification of hiPSCs number at day 4 of co-culture with *Myc^+/+^*, *Myc^+/-^* and *Myc^-/-^* mEpiSCs and in separate culture (*n* = 6). Data are shown as mean ± SEM. * p value <0.05, *** p value <0.001. **H.** Representative immunofluorescence staining of RFP and GFP on TdTomato hiPSCs in co-culture with *Myc^+/+^*, *Myc^+/-^* and *Myc^-/-^* GFP mEpiSCs on day 4 (GFP shown in green, RFP in red). Scale bar: 50 μm.

Taken together, these results capture the window of human cell loss in post-implantation chimeric embryos and place cell competition as a potential central barrier for human-mouse chimerism.

*In vitro* inter-species PSCs co-culture at the primed state has been previously used to study human-mouse cell competition in a controlled manner^14^, as primed PSCs are the *in vitro* counterpart of the post-implantation epiblast cells^5^. Similarly, *in vitro* culture of differentiating mouse PSCs expressing differential *Myc* levels has served as a valid model to study *Myc*-driven cell competition^21,22^. Thus, to understand if *Myc* is involved in interspecies cell competition at the primed state, we co-cultured mouse epiblast stem cells (mEpiSCs) with different MYC dosages with primed hiPSCs. To this end, GFP-expressing mouse embryonic stem cells (mESCs) isolated from *Myc^+/+^, Myc^+/-^* and *Myc^-/-^* blastocysts were converted into mEpiSCs using the AFI_2_XY medium described in^33^. Successful conversion was confirmed by assessing the expression of naïve and primed pluripotency markers in mESCs and mEpiSCs, respectively (Figure S1A, B). Moreover, we confirmed differential MYC protein levels between cells with different *Myc* genotypes both in naïve and primed culture conditions (Figure S1C-E). Importantly, mEpiSCs of different *Myc* genotypes displayed similar growth rates (Figure 2E). We then performed co-culture of *Myc^+/+^, Myc^+/-^* and *Myc^-/-^* mEpiSCs with primed hiPSCs for 4 days (Figure 2F). As previously reported^14^, when co-cultured with mouse cells, most of the human cells were eliminated: 99% of hiPSCs were eliminated in *Myc^+/+^* co-culture compared to separate culture on day 4 (Figure 2G). However, importantly, we observed significantly increased hiPSCs’ survival rates in the presence of *Myc*^+/-^ and *Myc*^-/-^ mEpiSCs, with a *Myc* dose-dependent effect (168% in *Myc*^+/-^ vs *Myc*^+/+^ co-culture, p value <0.05 and 319% in *Myc*^-/-^ vs *Myc*^+/+^ co-culture, p value <0.001) (Figure 2G, H). These data show that *Myc* plays a role in mouse-human interspecies cell competition at the primed state of pluripotency.

### *Myc* synergizes with *MYCL-BCL2L1* in primed hiPSCs to enhance interspecies chimerism at E9.5

To determine if the reduction of *Myc* in mouse embryos could increase human contribution *in vivo*, E2.5 embryos derived from the crossing of *Myc^+/-^* mice were injected with naïve TdTomato hiPSCs and transferred to pseudopregnant mothers. We retrieved the embryos at E6.5, genotyped for *Myc* and analyzed human cell contribution by qPCR, using primers specific for ALU sequence. Quantification showed no significant differences among *Myc* genotypes (*Myc^+/+^*: 0.011% ± 0.003; *Myc^+/-^*: 0.023% ± 0.009; *Myc^-/-^*: 0.012% ± 0.007; p value = ns) (Figure 3A, B). We also retrieved embryos at E9.5, however, hiPSCs presence was not detected at this stage (data not shown, *n* = 66). Thus, decreasing *Myc* levels in the mouse host embryo is not sufficient to generate robust human-mouse chimeras *in vivo* with naïve hiPSCs.

**Figure 3:**
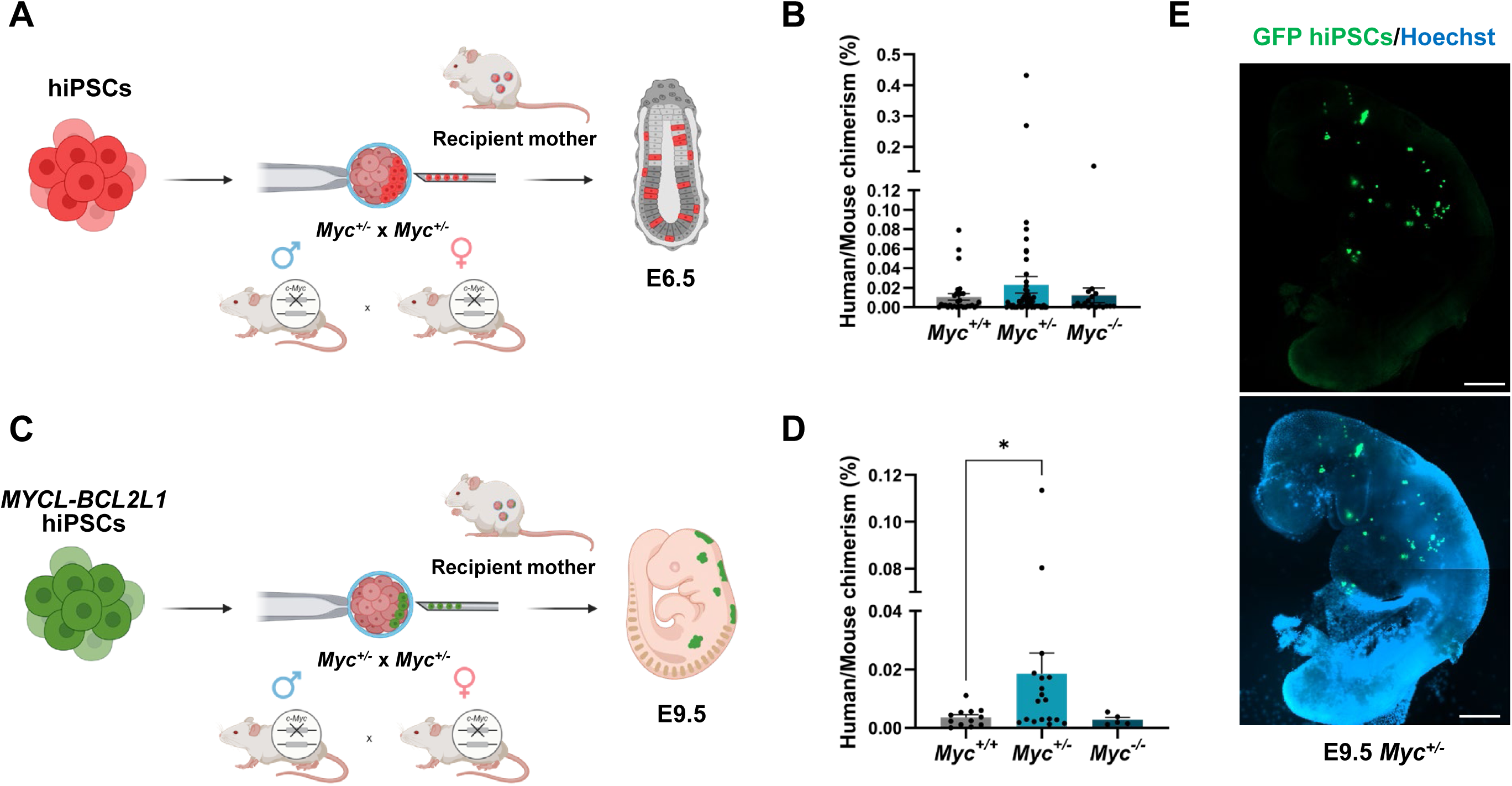
*In vivo* human-mouse chimera generation in *Myc*-deficient embryos. **A.** Schematic overview of the experimental design for E6.5 chimera generation with naïve TdTomato hiPSCs in *Myc*-deficient mouse embryos. **B.** Quantification of human chimerism in *Myc^+/+^*, *Myc^+/-^* and *Myc^-/-^* mouse embryos at E6.5. *Myc^+/+^* (*n* = 31), *Myc^+/-^* (*n* = 60) and *Myc^-/-^* (*n* = 18). Data are shown as mean ± SEM. p value = ns. **C.** Schematic overview of the experimental design for E9.5 chimera generation with primed *MYCL-BCL2L1* hiPSCs in *Myc*-deficient mouse embryos **D.** Quantification of human chimerism in *Myc^+/+^*, *Myc^+/-^* and *Myc^-/-^* mouse embryos at E9.5. *Myc^+/+^* (*n* = 12), *Myc^+/-^* (*n* = 18) and *Myc^-/-^* (*n* = 5). WT embryos were injected and transferred in parallel with embryos derived from *Myc^+/-^* matings to increase the number of *Myc^+/+^* embryos. Data are shown as mean ± SEM. * p value <0.05. **E.** Representative fluorescent images of E9.5 *Myc^+/-^* chimera generated with *MYCL-BCL2L1* GFP hiPSCs (in green). Nuclei are counterstained with Hoechst (in blue). Scale bar: 100 μm.

Recently, Sato et al. have shown that *MYCL* and *BCL2L1* overexpression in primed hPSCs allows the generation of human-mouse chimeras at mid- and late developmental stages^26^. Thus, to investigate whether reduced *Myc* levels in mouse embryos have a synergistic effect with *MYCL* and *BCL2L1* overexpression in human cells, we microinjected *MYCL-BCL2L1*-overexpressing GFP hiPSCs into mouse embryos carrying different *Myc* genotypes and evaluated human cell contribution at E9.5 (Figure 3C). We observed the presence of human cells within the mouse embryo using fluorescence microscopy and quantified their contribution by qPCR of ALU. Results showed a significant increase in chimerism level of *Myc^+/-^* embryos compared to *Myc^+/+^* (*Myc^+/-^*: 0.019% ± 0.007; *Myc^+/+^*: 0.004% ± 0.001; p value <0.05) (Figure 3D, E).

These results demonstrate that the modulation of *Myc* in the mouse host embryo combined with the use of hiPSCs with enhanced fitness and resistance to apoptosis increase human chimerism at mid-gestation.

### Rat - mouse chimerism increases in *Myc*-deficient mouse embryos

Rat cell chimerism in mouse can reach high levels, enabling organ complementation^34^. However, rat PSCs’ chimeric potential is lower interspecies compared to intraspecies^35^. We therefore set out to study whether *Myc* plays a role in rat-mouse interspecies barriers and if its modulation can have an impact on the efficiency of interspecies cardiac complementation. Thus, we first assayed cell competition *in vitro* by co-culturing TdTomato rat EpiSCs (rEpiSCs) with *Myc^+/+^*, *Myc^+/-^* and *Myc^-/-^* mEpiSCs for 4 days (Figure 4A, B). A high proportion of rEpiSCs survived in co-culture (18% in co-culture with *Myc^+/+^* mEpiSCs), as opposed to 1% hiPSCs (Figure 2G, H). Importantly, we observed significantly higher rat cell number when co-cultured with *Myc^-/-^* mEpiSCs compared to *Myc^+/+^* mEpiSCs (190% in *Myc^-/-^* vs *Myc^+/+^* co-culture, p value <0.01) (Figure 4A, B). These data suggest that *Myc*-mediated cell competition contributes to the interspecies barriers between rat and mouse.

**Figure 4:**
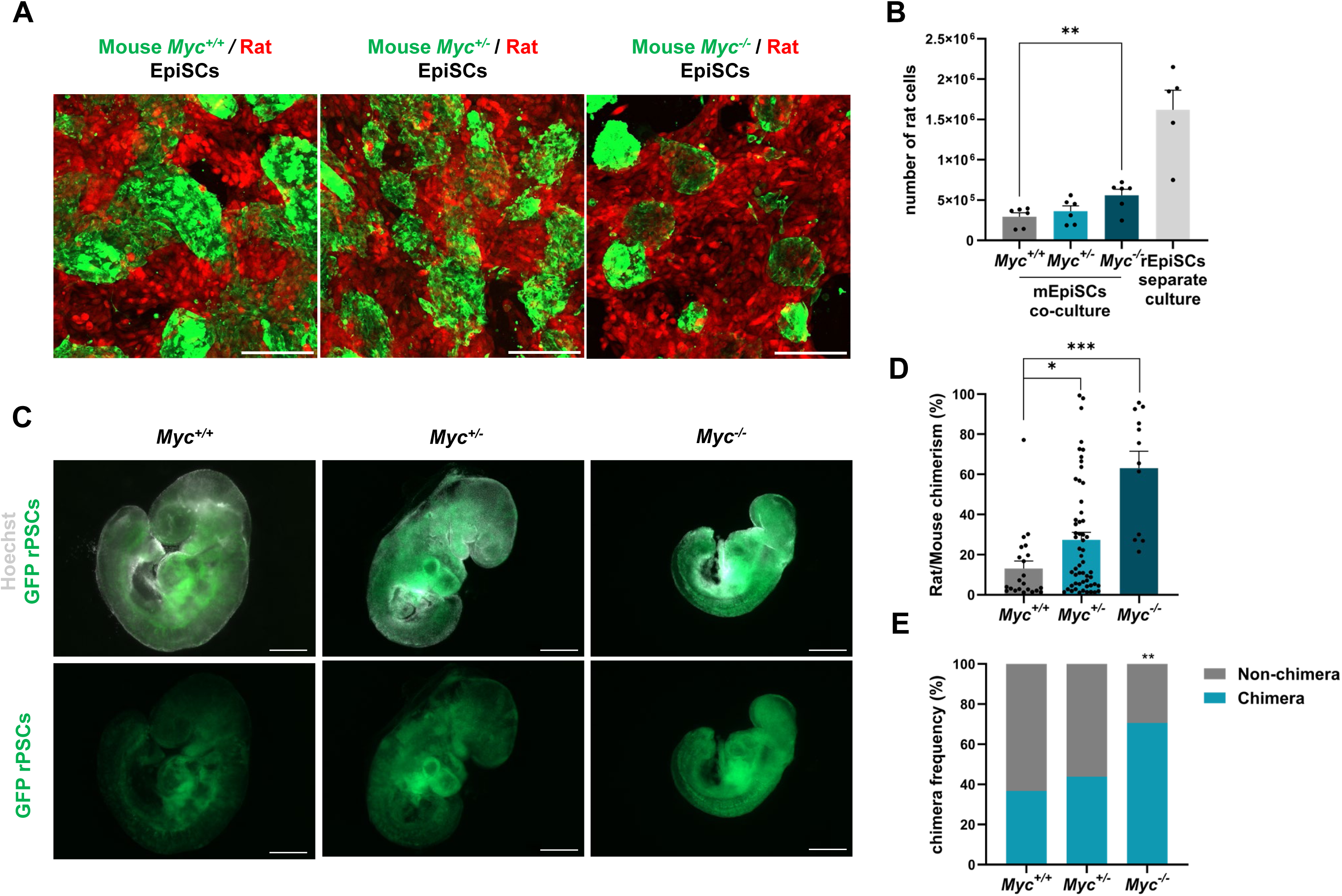
Rat-mouse *Myc*-driven interspecies cell competition. **A.** Representative immunofluorescence staining of RFP and GFP on TdTomato rEpiSCs in co-culture with *Myc^+/+^*, *Myc^+/-^* and *Myc^-/-^* GFP mEpiSCs at day 4. RFP shown in red, GFP in green. Scale bar: 50 μm. **B.** Quantification of rEpiSCs number at day 4 in co-culture with *Myc^+/+^*, *Myc^+/-^* and *Myc^-/-^* mEpiSCs and in separate culture (*n* = 5-6). Data are shown as mean ± SEM. ** p value <0.01. **C.** Representative fluorescence images of E9.5 rat-mouse chimeras generated with GFP rPSCs in *Myc^+/+^*, *Myc^+/-^* and *Myc^-/-^* embryos. Nuclei are counterstained with Hoechst (in white), GFP is shown in green. Scale bar: 500 μm. **D.** Quantification of rat chimerism in *Myc^+/+^*, *Myc^+/-^* and *Myc^-/-^* mouse embryos at E9.5. *Myc^+/+^* (*n* = 22), *Myc^+/-^* (*n* = 56) and *Myc^-/-^* (*n* = 12). Only chimeras with ≧1% of chimerism are included. Data are shown as mean ± SEM. * p value <0.05, *** p value <0.001. **E.** Quantification of rat-mouse chimera frequency in mouse embryos at E9.5: *Myc^+/+^* 36.67% (*n* = 60), *Myc^+/-^* 43.74% (*n* = 128) and *Myc^-/-^* 70.59% (*n* = 17). Data are shown as percentages (%). ** p value <0.01 vs *Myc^+/+^*.

Next, we assayed if *Myc* modulation in the host embryo could improve rat PSCs (rPSCs) chimerism *in vivo*. Therefore, we microinjected GFP rPSCs into host mouse embryos obtained from the breeding of *Myc^+/-^* mice and transferred the embryos to pseudopregnant mothers. Embryos were retrieved at E9.5, chimerism was analyzed by fluorescence visualization and quantified qPCR with rat- and mouse-specific primers. Individual embryos were then genotyped for *Myc* (Figure 4C, D). Rat cell contribution was inversely related to *Myc* dose in the host embryo: 13.1 ± 3.7% in *Myc^+/+^* embryos, 27.4 ± 3.7 % in *Myc^+/^*^-^ (p value <0.05 vs *Myc^+/+^*) and 63.2 ± 8.4 % in *Myc^-/-^* (p value <0.0001 vs *Myc^+/+^*). Furthermore, chimera generation frequency was higher in *Myc^-/-^* (70%) embryos compared to *Myc^+/+^* (37%; p value <0.01) (Figure 4E). Of note, we observed pronounced morphological abnormalities in *Myc*^-/-^ embryos. Consistent with this, Davis et al.^36^ reported that most *Myc*^-/-^ embryos are developmentally delayed at E9.5. Furthermore, we recovered fewer *Myc^-/-^* embryos than expected based on the Mendelian frequency (1:2:1 ratio; p < 0.0001; *Myc^-/-^*: 8.3% vs 25%), suggesting that high rat cell contribution may further compromise the viability of *Myc*-deficient embryos.

All in all, our *in vivo* results show that genetically decreasing *Myc* levels in the mouse host embryo increases rPSCs contribution to interspecies chimeras at mid gestation, in a dose-dependent manner.

### Modulation of *Myc*-driven cell competition improves the efficiency of interspecies heart complementation

As *Myc*-driven cell competition is a common driver of interspecies cell selection both in the human-mouse setting and in the rat-mouse setting, we sought to use the rodent interspecies model to test whether it would facilitate organ complementation. We have recently described the interspecies rat-mouse heart complementation using a cell ablation model (*Nkx2.5-Cre; R26-DTA* mice)^34^. Thus, we bred *Nkx2.5-Cre^+/+^* males with *Myc^+/-^; R26-DTA^+/+^* females for blastocyst complementation experiments. This breeding produces 100% acardiac embryos, 50% of which lack one *Myc* allele (*Nkx2.5-Cre*; *Myc^+/-^; R26-DTA*) (Figure 5A). GFP rPSCs were microinjected at the E2.5 stage, and heart complementation was analyzed at E10.5. Among the 797 embryos transferred, 44 displayed GFP-positive, beating, rPSC-derived hearts (Figure 5B-D). Assuming a Mendelian distribution, we would expect an approximately equal proportion of *Myc*^+/-^ and *Myc*^+/+^ embryos among the heart-complemented chimeras. Strikingly, genotyping revealed that 77.3% of heart-complemented chimeras were *Myc*^+/-^, corresponding to a 3.4-fold overrepresentation of *Myc*^+/-^ embryos among rat-mouse heart complemented chimeras. (*Myc*^+/-^ *n* = 34; *Myc*^+/+^ *n* = 10; p value <0.001) (Figure 5C, E). We next analyzed systemic chimerism level in both groups of heart-complemented chimeras, and average rat cell contribution was comparable between *Myc*^+/-^ and *Myc*^+/+^ embryos (85.0% ± 2.4 and 87.2% ± 4.9, respectively; p value = ns) (Figure 5F). Similarly, we observed no differences in heart development or in rat cell contribution to cardiomyocytes in *Myc^+/-^* and *Myc^+/+^* complemented embryos (99.3% **±** 0.7 and 99.6% ± 0.2, respectively; p value = ns, >600 cells per animal analyzed, *n* = 3) (Figure 5G).

**Figure 5:**
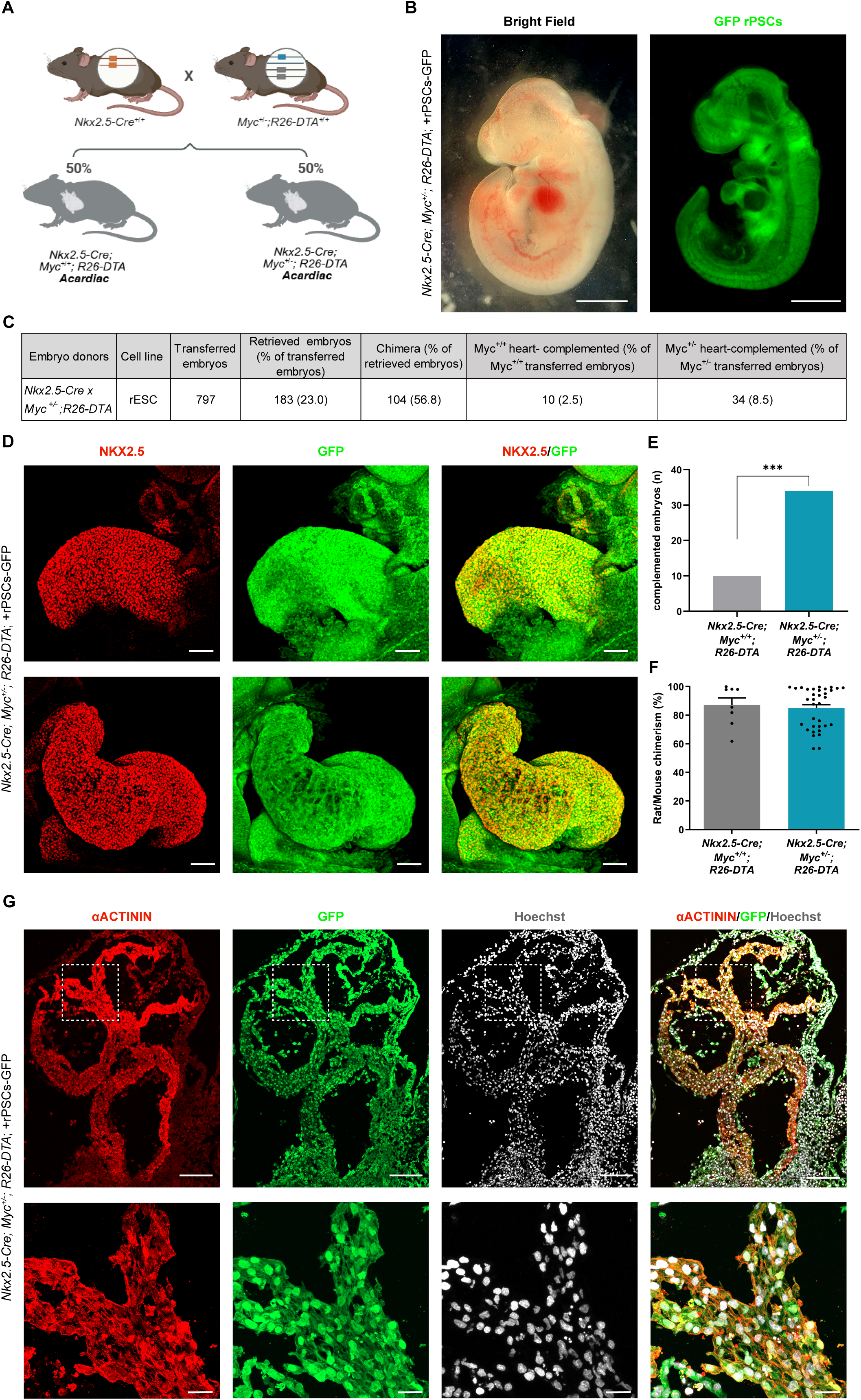
*Myc*-driven cell competition facilitates interspecies heart complementation at E10.5. **A.** Schematic representation of mouse strains crossed to generate acardiac embryos with varying *Myc* dosage for interspecies heart complementation. **B.** Representative whole-mount images of an E10.5 *Nkx2.5-Cre; Myc^+/-^; R26-DTA* rat-mouse chimera with a GFP-positive rPSC-derived heart. Bright field (left) and GFP fluorescence (green, right). Scale bar: 1 mm. **C.** Summary of interspecies heart complementation experiments, including the numbers of transferred embryos, retrieved embryos, chimeras, and heart-complemented embryos according to host *Myc* genotype. **D.** Representative orthogonal projections of confocal stacks of the heart from a *Nkx2.5-Cre; Myc^+/-^; R26-DTA* rat-mouse chimera, whole-mount stained for NKX2.5 (NKX2.5 in red; and GFP in green). Left view (upper panels) and right view (bottom panels). Scale bars: 100 µm. **E.** Total number of *Myc^+/+^*(*n* = 10) and *Myc^+/-^* (*n* = 34) *Nkx2.5-Cre; R26-DTA* complemented embryos. *** p value <0.001. **F.** Rat chimerism levels determined by qPCR using species-specific rat and mouse *Meox2* primers in *Nkx2.5-Cre; Myc^+/-^; R26-DTA* (*n* = 34) and *Nkx2.5-Cre; Myc^+/+^; R26-DTA* (*n* = 8). Data are shown as mean ± SEM. p value = ns. **G.** Representative αACTININ immunofluorescence staining of the complemented heart from a *Nkx2.5-Cre; Myc^+/-^; R26-DTA* rat-mouse chimera. CMs marker αACTININ (in red), GFP (in green) and Hoechst (in white). Magnified views of the boxed areas are shown in bottom panels. Scale bars: 100 μm and 20 μm (magnified views).

Overall, these data show that genetic modulation of host *Myc* levels increases the efficiency of interspecies heart complementation in the rat-mouse setting.

## DISCUSSION

In this study, we show that *Myc*-mediated cell competition is an interspecies barrier for the generation of xenogeneic organs. Genetically modulating *Myc* levels in the host embryos, we diminished the host competitive pressure both in the human-mouse and rat-mouse systems, and we increased the efficiency of rat-mouse cardiac complementation. Our *in vitro* and *ex vivo* studies show that *Myc* regulates interspecies cell competition at the primed state of pluripotency, while the partial elimination of injected naïve hiPSCs observed in the pre-implantation mouse embryo is not rescued by *Myc* modulation. Similarly, Zheng et al. have shown *in vitro* that primed cells undergo interspecies cell competition, while naïve cells do not^14^. These results are in line with mouse studies showing that pluripotency plays a major role independently of *Myc* levels in the exogenous cells’ selection in pre-implantation intraspecies chimera embryos^30^.

We have previously observed that naïve hiPSC cultures are themselves heterogeneous and contain cells with distinct developmental states^37^. It is therefore possible that the cells eliminated shortly after injection represent a subpopulation with reduced pluripotency or reduced capacity to remain proliferative. In our experiments, we show that by 48 h post-injection engrafted human cells were predominantly pluripotent and proliferative, whereas Caspase-3 expression was restricted to a minority of cells. Indeed, at 72 h, human cell number is increased. Therefore, the human naïve iPSCs that are able to engraft, proliferate and maintain pluripotency in the preimplantation mouse host embryo, unlike in the rabbit and cynomolgus monkey embryos, where they stall in G1 phase and differentiate prematurely^38^.

Strikingly, as development progressed, we observed a marked reduction in human cell contribution between E5.5 and E6.5, coinciding with the perigastrulation/gastrulation period and the developmental window in which *Myc*-driven cell competition is active in the mouse epiblast^15^. At this stage, epiblast cells are transitioning toward primed pluripotency, providing a developmental context compatible with the onset of *Myc*-dependent competition. Consistent with our *ex vivo* observations, *in vitro* co-culture of primed hiPSCs with *Myc*^+/+^, *Myc*^+/-^ or *Myc*^-/-^ mEpiSCs revealed a dose-dependent effect of mouse *Myc* levels on xenogeneic cell competition, with progressively lower mouse MYC levels associated with increased human cell survival. Co-culture of mouse and rat EpiSCs showed similar results, although we only detected significant differences with *Myc^-/-^* cells, probably because of a lower selection pressure *in vitro*. *In vivo* indeed, host *Myc* heterozygosity was enough to significantly enhance chimerism in the rat-mouse setting.

Altogether, these findings extend the role of *Myc*-dependent cell competition from an endogenous mechanism of epiblast cell selection to a mechanism that can be exploited to increase interspecies chimerism.

In the human-mouse system however, host *Myc* modulation alone was not sufficient to increase human cell contribution. This difference is consistent with the greater evolutionary distance between mouse and human compared with mouse and rat and suggests that *Myc*-mediated cell competition represents one of several barriers acting in parallel in evolutionarily distant species combinations. Indeed, human–mouse chimerism is constrained by multiple mechanisms, including cell-adhesion incompatibility^11^ innate immune responses^12^, and NF-κB-driven cell competition pathways^14^. Several strategies have been tested to overcome these barriers^2,4,10–14,24–28,39^. All these approaches have shown to increase the contribution of human cells to mouse and pig embryos, however, despite these advances, even optimized strategies have generally produced relatively low levels of human chimerism. Although humanized kidney primordia have recently been generated in nephric-defective pig embryos^4^, substantial donor-cell contribution throughout the target organ remains a major challenge. Together, these observations support a model in which human-mouse chimerism is constrained by multiple partially independent barriers rather than by a single dominant mechanism. Our findings support this model. Combining host *Myc* reduction with enhanced donor-cell fitness and resistance to apoptosis through *MYCL*-*BCL2L1* overexpression allowed us to appreciate an increased hiPSCs chimerism in *Myc^+/-^* embryos compared to *Myc^+/+^* embryos. Nevertheless, even with this combined strategy, chimeric contribution is still suboptimal, highlighting the need to address additional barriers to achieve more extensive human cell contribution. Our experiments in the rodent interspecies system demonstrate a conserved role for *Myc*-driven cell competition in determining xenogeneic cell selection *in vitro* and *in vivo*, with a clear dose-dependent relationship between host *Myc* levels and rat cell contribution *in vivo*. In contrast, Zheng et al. reported that NF-κB pathway of interspecies cell competition is not conserved in the rat-mouse system^14^.

Importantly, the functional relevance of *Myc* modulation was demonstrated with heart blastocyst complementation. In *Nkx2.5-Cre*; *Myc*^+/−^; *R26-DTA* embryos, host *Myc* reduction increased the efficiency of rat cell-mediated cardiac complementation. The rationale is that increasing the fraction of embryos achieving sufficient donor cell contribution would increase the probability that the donor population reaches the threshold required to repopulate the depleted cardiac niche. Indeed, mean chimerism level among successfully complemented embryos was similar between *Myc^+/+^* and *Myc^+/-^* hosts, consistent with a minimum level of donor-cell contribution being required for heart complementation. Therefore, it is plausible to speculate that this approach could be used to enhance the complementation efficiency across other organ systems.

In summary, our work identifies *Myc*-driven cell competition as an important determinant of interspecies chimera formation and demonstrates that modulation of host-embryo fitness can improve blastocyst complementation without genetically modifying donor PSCs. Our data further indicate that the effect of *Myc* dosage is developmentally restricted, starting from the peri-gastrulation transition to primed pluripotency. Although *Myc* modulation alone is insufficient to overcome the multiple barriers limiting human-animal chimerism, combining host-directed modulation of cell competition with donor-cell engineering substantially improves human cell contribution. These findings establish host embryo *Myc* as a complementary target for overcoming xenogeneic barriers and provide a framework for integrating host- and donor-directed interventions to advance the generation of humanized organs in large-animal hosts.

## ACKNOWLEDGEMENTS

We would like to thank the staff of the flow cytometry core, and the animal facility at CIMA Universidad de Navarra for their technical and intellectual assistance. We also thank the Imaging platform at CIMA Universidad de Navarra for developing the Fiji macro used for MYC quantification, and Miguel Torres (CNIC, Madrid, Spain) for kindly sharing reagents and technical advice. This work was supported by grants from ‘la Caixa’ Foundation, LCF/PR/HR24/00152; Ministerio de Ciencia e Innovación, PID2021-122589OB-I00; Gobierno de Navarra, 0011-1411-2022-000092; Ministerio de Ciencia, Innovación y Universidades VOLVAD (PID2022-142562OB-I00) funded by MICIU/AEI /10.13039/501100011033 and by the FEDER EU; Gobierno de Navarra, GN2025/15; Instituto de Salud Carlos III and co-financed by NextGenerationEU. Plan de Recuperación Transformación y Resiliencia”. TERAV RD21/0017/0009 & TERAV + RD24/0014/0010; AMED (JP22bm1004002, JP23bm1123041 and JP26bm1123090 to H. Nakauchi); the Leducq Foundation (to H. Nakauchi), and Japan Society for the Promotion of Science (JSPS) grants (20H03170, 23H02401, 23K27094, 26K01930 and 26H01750 to H.M.. A.V. was supported by an FPU fellowship (FPU23/01472) from the Ministerio de Ciencia, Innovación y Universidades.

## AUTHOR CONTRIBUTIONS

G.C. and X.L.A. designed the project, planned the experiments, interpreted the results and wrote the manuscript. P.B., A.V., M.M. and G.C. performed the experiments, recorded and analyzed the data and edited the manuscript. G.A. performed embryo transfer and vasectomies and edited the manuscript. C.B. and E.I. assisted with experiments and edited the manuscript. M.M.M., S.H., F.A.G-V., A.P-R., G.Am., G.M., H.M., and H.N., provided materials, technical advice or both, and edited the manuscript. F.P. and X.L.A. provided funding.

## DISCLOSURE

The authors declare no competing interests.

### Declaration of generative AI and AI-assisted technologies in the writing process

During the preparation of this manuscript, the authors used ChatGPT (OpenAI) to assist with language editing and improve the clarity and grammatical accuracy of the text. All AI-assisted suggestions were critically reviewed and edited by the authors, who take full responsibility for the final content of the manuscript.

## MATERIALS AND METHODS

### EXPERIMENTAL MODEL AND SUBJECT DETAILS

#### Animals

*Sox2-Cre* males (B6.Cg-*Edil3^Tg(Sox2-cre)1Amc^*/J; strain #008454, The Jackson Laboratory), which express Cre recombinase in all epiblast cells^40^, were crossed with *Myc-flox* females (B6.129S6-*Myc^tm2Fwa^*/Mmjax; strain #032046, The Jackson Laboratory)^41^ to establish the *Myc^+/-^* colony.

*R26-DTA* mice (B6.129P2-Gt(ROSA)26Sor*^tm1(DTA)Lky^*/J; strain #009669, The Jackson laboratory)^42^, were crossed with *Myc^+/-^* mice and *Myc^+/-^; R26-DTA^+/-^* mice were crossed with *R26-DTA^+/+^* mice to establish the *Myc^+/-^; R26-DTA^+/+^* colony.

*Nkx2.5-Cre* mice (B6.129S1(SJL)-*Nkx2-5^tm2(cre)Rph^*/J; strain #024637 The Jackson laboratory)^43^ were crossed and maintained as *Nkx2.5-Cre*^+/+^ for the experiments.

All the aforementioned strains were crossed with DBA/2JRj mice (Janvier Labs) and maintained in a 50% mixed background C57BL/6; DBA/2 to ensure optimal embryo quality for chimera generation.

WT mice with C57BL/6; DBA/2 mixed background were obtained by crossing C57BL/6J mice (Janvier Labs) with DBA/2JRj mice (Janvier Labs).

CD1 male mice (Janvier Labs) were vasectomized at 6-8 weeks of age and used as sterile studs to induce pseudopregnancy in CD1 females, which were in turn used as recipients for microinjected embryos. All animals were housed under specific pathogen-free conditions (SPF) and an *ad libitum* feeding and water intake regime. All procedures were approved by the ethical committee of the University of Navarra and followed governmental guidelines for laboratory animals care and safety.

### Cell lines

#### Human iPSC lines

For *in vitro* chimerism analysis, cell line G15.AO^44^ provided by Dr. Rodriguez-Madoz’s lab was cultured using the 5iLAF naïve medium described in^45^ and cell lines HPD03 and HPD06^46^ were cultured in PXGL naïve medium^47^.

Prior to co-culture *in vitro* experiments, G15.AO cells were cultured under primed conditions by using the AFI_2_XY medium described in^33^.

For *in vivo* chimera generation, the G15.AO cell line was grown in naïve 5iLAF medium and the 7F3669#1 BCL2L1-eGFP-MYCL-tetOFF cell line^26^ was cultured in StemFlex™ primed medium (Gibco, #A3349401), supplemented with 10 µM of XAV939 (Sigma-Aldrich, #X3004) and 1µg/mL Doxycycline (Sigma Aldrich, #D9891-10G). G15.AO, HPD03 and HPD06 cells were transduced with TdTomato lentivirus (Addgene #22478). Naive cells were cultured at 37°C, with 5% CO_2_, and 5% O_2_ and primed cells with 20% O_2_. Naïve cells were passaged by dissociation using a 1:1 dilution of TrypLE Express (Gibco, #12605-028) and PBS containing 0.25 mM EDTA (Invitrogen, #AM9260G) and primed cells with TrypLE every 4-5 days. 10 µM Y-27632 was added to the media 1 h before splitting and kept for 24 h after replating (except for 7F3669#1, where 2 µM was used). All cell lines were cultured on irradiated MEFs (iMEFs) except for HPD06, which was cultured on 10% ES cell FBS-coated plates (Gibco, #16141079), diluted in KnockOut DMEM (Gibco, #10829-018)^48^. iMEFs were plated in DMEM High Glucose medium (Gibco, #41966-029) supplemented with 15% FBS (Capricorn, #FBS-16A), 100 U/mL penicillin/ streptomycin (Gibco, #15140-122), 2 mM GlutaMAX (Gibco, # 35050-038), 0.1 mM NEAA (Gibco, #11140-035) and 0.1 mM 2-mercaptoethanol (Gibco, #31350-010), on 0.1% gelatin solution (Sigma-Aldrich, #G1393) coated-plates and cultured at 37°C with 5% CO_2_ and 20% O_2_.

#### Mouse ESC lines

*Myc^+/-^* mice were intercrossed by natural mating to obtain embryos for mESC isolation. Blastocysts were isolated at E3.5, zona pellucida was removed with a short treatment with Pronase (Roche, #10165921001), and embryos were individually cultured in 48-well plates on iMEFs, in KSR LIF 2i medium: KnockOut DMEM (Gibco, #10829-018) supplemented with 15% KSR (Gibco, #10828-028), 2 mM GlutaMAX (Gibco, #35050-038), 50 U/mL penicillin/streptomycin (Gibco, #15140-122), 0.1 mM non-essential amino acids (NEAAs; Gibco, #11140-035), 0.1 mM 2-mercaptoethanol (Gibco, #31350-010), and 1,000 U/mL mouse LIF (Sigma-Aldrich, #ESG1107) supplemented with 3 μM CHIR99021 (Axon, #1386) and 1 μM PD0325901 (Axon, #1408). Cells were cultured at 37°C, with 5% CO_2_, and 20% O_2_ and were passaged every 3-4 days using TrypLE Express (Gibco, #12605-028). To collect samples for genotyping, established cell lines were cultured on 0.1% gelatin solution coated-plates for 3 passages to remove iMEFs.

#### Rat PSC lines

Rat embryonic stem cells (rESCs) lines used for chimera generation were isolated from Sprague-Dawley (SD) eGFP blastocysts (SD-Tg(GFP)1BalRrrc) from RRRC, as described in^49^. The following cell lines were used: ATCrSD4, ATCrSD13, ATCrSD27, ATCrSD28, ATCrSD30, ATCrSD31, ATCrSD43 and ATCrSD78. Rat ESCs were cultured on irradiated iMEFs with N2B27 3i medium: Neurobasal medium (Gibco, #21103-049) and DMEM/F-12 (Sigma-Aldrich, #D6421) were mixed 1:1 and supplemented with 0.5X B27 (Gibco, #17504044), 0.5X N2 (Gibco, #17502048), 10^3^ U/mL recombinant rat LIF (Sigma-Aldrich, #ESG2206), 100 U/mL penicillin/streptomycin (Gibco, #15140-122), 0.1 mM 2-mercaptoethanol (Gibco, #31350-010), and the small-molecule inhibitors (3i) CHIR99021 (Axon, #1386), PD0325901 (Axon, #1408) and A-83-01 (Tocris, #2939) at 1 µM each. Cells were cultured at 37°C, with 5% CO_2_, and 20% O_2_ and were passaged every 3-5 days using Accutase (Gibco, #A1110501) to partially dissociate colonies. Prior to *in vitro* co-culture experiments, the rESC line ATCe-WK10^49^ was transduced with TdTomato lentivirus (Addgene, #22478) and cultured in the AFI_2_XY medium described in^33^.

## METHOD DETAILS

### Interspecies co-culture experiments

Conversion to mouse/rat EpiSCs and primed hiPSCs was conducted using AFI_2_XY medium^33^ over iMEFs. Neurobasal medium (Gibco, #21103-049) and DMEM/F-12 (Sigma-Aldrich, #D6421) mixed 1:1, with 0.5X B27 (Gibco, #17504044), 0.5X N2 (Gibco, #17502048), 2 mM GlutaMAX (Gibco, #35050-038), 0.1 mM non-essential amino acids (NEAA; Gibco, #11140-035), 100 U/mL penicillin-streptomycin (Gibco, # 15140-122) and 0.1 mM β-mercaptoethanol (Gibco, #31350-010): N2B27 basal medium, supplemented with 5% KSR (Gibco, #10828-028), 12 ng/mL recombinant human FGF-basic (Gibco, #100-18B), 20 ng/mL Activin A (Gibco, #120-14), 2 µM IWP2 (Tocris, #3533), 5 µM XAV939 (Sigma-Aldrich, #X3004) and 5 μM Y-27632 (Axon Medchem, #Axon 1683).

Once mESCs with the three *Myc* genotypes (*Myc^+/+^*, *Myc^+/-^* and *Myc^-/-^*) were established in AFI_2_XY, their growth rates were measured: after plating 100,000 cells in 12-well plates over iMEFs, cells were collected at day 3 and 5 and counted using a Cellometer K2 (Revvity). An iMEFs-only well was processed to eliminate the counting of iMEFs from mouse-seeded wells.

For co-culture experiments, 200,000 cells of primed hiPSCs or rEpiSCs were seeded together with 200,000 mEpiSCs in one well of a 12-well plate; Y-27632-free AFI_2_XY (AFI_2_X) media was used throughout the experiment. Culture medium was refreshed daily, and the number of cells was quantified on day 4. For that purpose, cells were detached using TrypLE Express (Gibco, #12605-028), resuspended in FACS buffer (PBS 1mM EDTA, 25 mM HEPES, 1% BSA, pH=7) and filtered through sterile-cap cytometer tubes. Taking advantage of the fluorescent reporters’ expression (TdTomato in rat and human cells and GFP in mouse cells), cell number was obtained by gating the fluorescent populations using FACSCanto II Cytometer (BD Bioscience) and FACSDiva software. For separate cultures, cells were dissociated and counted using Cellometer K2 (Revvity). An iMEFs-only well was processed to subtract the number of iMEFs from PSCs-seeded wells.

### Superovulation and embryo microinjection

8 to 10-week-old WT, *Myc^+/-^* or *Myc^+/-^; R26-DTA^+/+^* females were superovulated by intraperitoneal injections of 5U of PMSG (MSD Animal Health; Foligon^®^) and hCG (DIVASA-189 FARMAVIC; Veterin Corion^®^) with a 47 h interval and mated with WT, *Myc^+/-^* or *Nkx2.5-Cre^+/+^* males, respectively. Embryos were collected at E2.5 and microinjected with the corresponding number of PSCs (6 rPSCs, 10 5iLAF naïve hiPSCs, 4 primed hiPSCs) with an Eppendorf TransferMan NK2 micromanipulator coupled to a Leica DMI 3000B microscope.

### Chimera generation *in vivo*

After microinjection, embryos were cultured O/N at 37°C, with 5% CO2, and 5% O2 in KSOM (Life Global, #LGGG-050) supplemented with 4 mg/mL BSA (Sigma Aldrich, #A9576) (KSOM-BSA) mixed 1:1 with either N2B27 3i medium for rPSCs heart-complementation experiments, 5iLAF + 400 µM Z-VAD-FMK (Apex Bio, #A1902) for naïve 5iLAF G15AO hiPSCs chimeras, or N2B27 basal medium for primed 7F3669#1 BCL2L1-eGFP-MYCL-tetOFF hiPSCs chimeras. Embryos were seeded in groups of 15, in 30 µl drops overlaid with Nidoil (Nidacom, #VNI0049). In experiments for human-mouse chimera generation using the 7F3669#1 BCL2L1-eGFP-MYCL-tetOFF cell line Doxycycline was removed from the cells’ medium 3 days before microinjection and WT embryos were microinjected in parallel with the embryos derived from *Myc^+/-^* matings to increase the number of *Myc^+/+^* for the analysis. On the following day, embryos were transferred into the uterus of E2.5 CD1 pseudopregnant females (up to 12 embryos/horn). The recipients were sacrificed at different time points: E6.5 and E9.5 for human-mouse chimera; E9.5 for rat-mouse chimera and E10.5 for heart complementation experiments using rPSCs.

### *In vitro* culture of chimeric embryos

For human cell contribution analysis in pre-implantation stage, *Myc*-deficient embryos microinjected with naïve 5iLAF G15AO cells were cultured for 72 h in 5iLAF medium, in groups of 15 embryos in 30 µL drops under mineral oil at 37°C with 5% CO_2_ and 5% O_2_.

To analyze the effect of apoptosis on early human engraftment, WT embryos microinjected with naïve 5iLAF G15AO cells were cultured in KSOM-BSA supplemented with Z-VAD-FMK 200 µM (Apex Bio, #A1902) for 24 h,48 h or 72 h.p.i. The same volume of DMSO (Sigma Aldrich, #D2650) was added to KSOM-BSA in control samples. Embryos were cultured in groups of 15 in 30 µL drops under mineral oil at 37°C, 5% CO_2_, 5% O_2_.

For immunofluorescence staining at 48 h.p.i., WT embryos injected with naïve PXGL HPD06 hiPSCs were cultured in groups of 15 in 30 µL drops of PXGL medium under mineral oil at 37°C, with 5% CO_2_ and 5% O_2_ for 48 h.

For mouse embryo culture up to the E6.5 equivalent stage, WT embryos injected with naïve PXGL HPD03 hiPSCs were cultured for 48 h in PXGL drops and then plated individually on Matrigel (Corning, #CLS354230) coated-96-well plates with the medium described in^31^ (culture wells were coated one day before embryo plating): basal medium comprises CMRL-1066 (Thermo Fisher, #11530037) supplemented with 1 mM GlutaMAX (Gibco, #35050-038), 100 U/mL penicillin-streptomycin (Gibco, #15140-122), 1 mM Sodium Pyruvate (Gibco, #11360-039), 0.5X N2 (Gibco, #17502048) and 0.5X B27 (Gibco, #17504044). Day 1-2 (D1-2) medium was supplemented with 10% ESCs FBS (Gibco #A5256701) and added to the solidified Matrigel 3 h before use. D3 medium was supplemented with 20% ESCs FBS (Gibco #A5256701), D4 medium with 30% KSR (Gibco, #10828-028) and D5 medium with 20% KSR and 10% Rat serum (Janvier Labs, produced upon request). All media were equilibrated O/N before use. Single embryos were seeded on coated plates and cultured at 37°C, with 5% CO_2_ and 20% O_2_ in a humidified atmosphere with D1-2 medium for the first two days. Subsequent media changes (D3, 4 and 5) were performed every 24 h over a 37°C pre-warmed plate and avoiding long exposure of embryos to atmospheric conditions. For the time-lapse imaging over 4 days, culture plates were placed into a temperature- and CO_2_-controlled chamber of a fluorescence microscope (Zeiss Cell Observer® Z1) during the imaging session. On day 5 of culture, E6.5-equivalent stage embryos were collected after imaging and analyzed through immunofluorescence staining.

### Lentiviral production and cell transduction

Mouse *Myc^+/+^*, *Myc^+/-^* and *Myc^-/-^* cell lines were transduced with pWPXL lentiviral construct (Addgene # 12257) driving constitutive expression of eGFP, while rat ATCrWK1 and human G15.AO, HPD03 and HPD06 cell lines were transduced with FUtdTW (Addgene #22478) driving TdTomato constitutive expression. Lentiviral particles were produced in the HEK 293T cell line after co-transfection of pWPXL or FUtdTW plasmids with psPax2 (Addgene # 12260) and pMD2.G (Addgene # 12259) packaging plasmids. Lentiviral particles were concentrated 10x by ultracentrifugation at 20,000 g for 2 h and 100 μL of the virus production was added onto a well of a 6-well plate with the above-mentioned cell lines. One week later, cells were dissociated with Accutase (for rat cells) (Gibco, #A1110501) or TrypLE Express (for human and mouse cells) (Gibco, #12605-028) and eGFP-positive or TdTomato-positive cells were sorted using FACS Aria (BD Bioscience) and subcultured.

### Immunofluorescence staining

#### Immunocytochemistry

Mouse *Myc^+/+^*, *Myc^+/-^* and *Myc^-/-^* ESCs and EpiSCs were cultured over iMEFs in 8-well chamber slides (Thermo Scientific Nunc, #177445) until they reached 60%-70% confluence. Then, cells were washed with PBS CaCl_2_^+^MgCl_2_^+^ (Gibco #14040-091) and fixed with a 4% PFA solution in PBS for 10 min at 4 °C. After three washes in PBS, they were permeabilized with PBS 0.1% Triton X-100 (Sigma-Aldrich, #T8787) for 10 min at RT, washed again and then blocked in PBS 1% BSA (Sigma-Aldrich, A9647) for at least 1 h at RT. Samples were stained with the following primary antibodies in blocking solution O/N at 4°C: anti-GFP (1:500; Abcam, #ab6673), anti-RFP (1:2000; Rockland, #600-401-379-RTU), anti-MYC (1:100; Merck Millipore, #06-340-I), anti-NANOG (1:50, Abcam #ab80892), anti-OCT4 (1:100; Santa Cruz Biotechnology, #sc-9081), anti-SOX2 (1:50; Merck Millipore, #ab5603), anti-OTX2 (1:50; R&D, #AF1979). After three washes in PBS to remove unbound antibodies, samples were incubated with the corresponding secondary antibody for 1 h at RT in darkness (dilution 1:500 in blocking solution); then, after another three washes in PBS, nuclear counterstain was performed with Hoechst 33342 (Thermo Scientific, #H21492) at 1:1000 dilution in PBS for 15 min at RT in the dark.

#### Whole-mount immunostaining

##### Pre-implantation embryos

Embryos were fixed in 4% PFA in PBS for 10 min at RT, permeabilized and blocked in PBS containing 0.1% Triton X-100 (Sigma-Aldrich, #T8787) and 3% BSA (Sigma-Aldrich, A9647) for 1.5 h at 4 °C. Primary antibodies were incubated O/N at 4 °C in PBS containing 0.1% Tween-20 (Sigma-Aldrich, #P2287) and 1% BSA (blocking solution): Anti-Human Nuclear antigen (1:200; Thermo scientific, #MA5-33098), Anti-hNANOG (D73G4) (1:100; Cell Signaling, #4903), Anti-Cleaved Caspase-3 (1:200; Cell Signaling, #9664), Anti-SOX17 (1:200 R&D, # AF1924), Anti-GATA3 (1:50 Abcam, #ab199428), Anti-Ki67 (1:200 Abcam, #ab16667-1001). Following three 20-min washes in PBS containing 0.1% Tween-20 at RT, embryos were incubated with the corresponding secondary antibodies (dilution 1:500 in blocking solution) and Hoechst 33342 (1:500, Thermo Scientific, #H21492) as a nuclei counterstain for 2 h at RT in the dark. Embryos were then washed 3x20 min in PBS 0.1% Tween-20 and placed individually on glass-bottom MatTek dishes (MatTek #P35G-1.5-14-C) in 50 μL PBS droplets for imaging.

##### E6.5 embryos

E6.5 equivalent stage embryos developed *in vitro* were stained using cell culture inserts (Millipore, #PIXP01250) to facilitate embryos handling. Embryos were removed from Matrigel and fixed in 4% PFA in PBS for 20 min at 4 °C, then washed 10 min in PBS twice, and permeabilized in PBS containing 0.2% Triton X-100 (Sigma-Aldrich, #T8787) for 10 min at RT. A blocking step was performed O/N at 4 °C in PBS containing 3% BSA and 0.1% Triton X-100 (blocking buffer). Primary antibodies diluted in blocking buffer were incubated for 48 h at 4 °C: Anti-OCT4 (1:100; Santa Cruz Biotechnology, #SC-9081), Anti-Human Nuclear Antigen (1:200; Thermo Scientific, #MA5-33098). After four washes in PBS containing 0.05% Triton X-100 10 min at RT, embryos were incubated with the secondary antibodies (diluted 1:500 in blocking buffer) and Hoechst 33342 (1:500 Thermo Scientific, #H21492) for 4 h at RT in the dark, followed by four 10 min washes in PBS containing 0.05% Triton X-100. Embryos were placed individually in 50 μL drops of PBS mixed 1:1 with Glycerol (Sigma-Aldrich, #G7757) on glass-bottom MatTek dishes (MatTek #P35G-1.5-14-C) and covered with glass coverslips for imaging.

##### E10.5 embryos

Whole-mount immunostaining for NKX2.5 (1:300; Santa Cruz, #SC-8697) was performed on rat-mouse heart-complemented chimeras, as previously described^34^

#### Immunohistochemistry

Embryos were fixed in 4% PFA solution in PBS O/N at 4 °C. For cryopreservation, samples were dehydrated through a sucrose gradient (10-20-30% solutions in PBS) at 4 °C and then embedded in OCT compound (Tissue-Tek, #4583 Sakura) and stored at -80 °C. Tissues were sliced with a microtome at 8 μm thickness. Each section was incubated with a permeabilization-blocking solution containing 1% BSA and 0.3% Triton X-100 (Sigma-Aldrich, #T8787) for 1 h at RT and subsequently with the primary antibody O/N at 4 °C: anti-αACTININ (1:400; Sigma Aldrich, #A7811), anti-GFP (1:200; Invitrogen, #A11122). After three washes with PBS 0.3% Triton X-100 sections were incubated with secondary antibodies diluted 1:500 in permeabilization-blocking solution for 2 h, at RT. After three washes of 5 min in PBS 0.3% Triton X-100, sections were counterstained with Hoechst 33342 (1:1000; Thermo Scientific #H21492) in PBS 0.3% Triton X-100 for 15 min at RT and washed in PBS for 5min.

#### Imaging

Images were acquired using a fluorescence microscope (Zeiss Axio Imager 2) or a Confocal Scanning Laser Microscope (Zeiss LSM 800) equipped with ZEN 2.3 system software. Fiji software was used to create composite images.

### Genotyping and quantitative real-time PCR

Genomic DNA from an ear punch of embryo-donor mice and from placental tissue of heart-complemented chimeras was extracted and PCR amplified using the KAPA HotStart Mouse Genotyping Kit (Roche, #KK7352).

DNA from chimeric blastocysts and embryos at E6.5, E9.5 and E10.5 was extracted with crude DNA extraction buffer (125 µg/mL proteinase K; 100 mM Tris-HCl (pH 8.3); 100 mM KCl; 0.02% Gelatin solution; 0.45% Tween 20). Blastocysts and embryos at E6.5 and E9.5 were genotyped by qPCR using PowerUp SYBR Green Master Mix (Applied Biosystems, #A25742) (Primers are listed in Table S1).

Chimerism levels of all *in vivo* generated chimeras were measured by qPCR of embryo’s genomic DNA using species-specific primers targeting mouse *Meox2*, rat *Meox2* and human *ALU* sequence (Table S1) and PowerUp SYBR Green Master Mix. Quantification was performed using standard curves generated from known concentrations of mouse, rat and human genomic DNA.

**Table S1:**
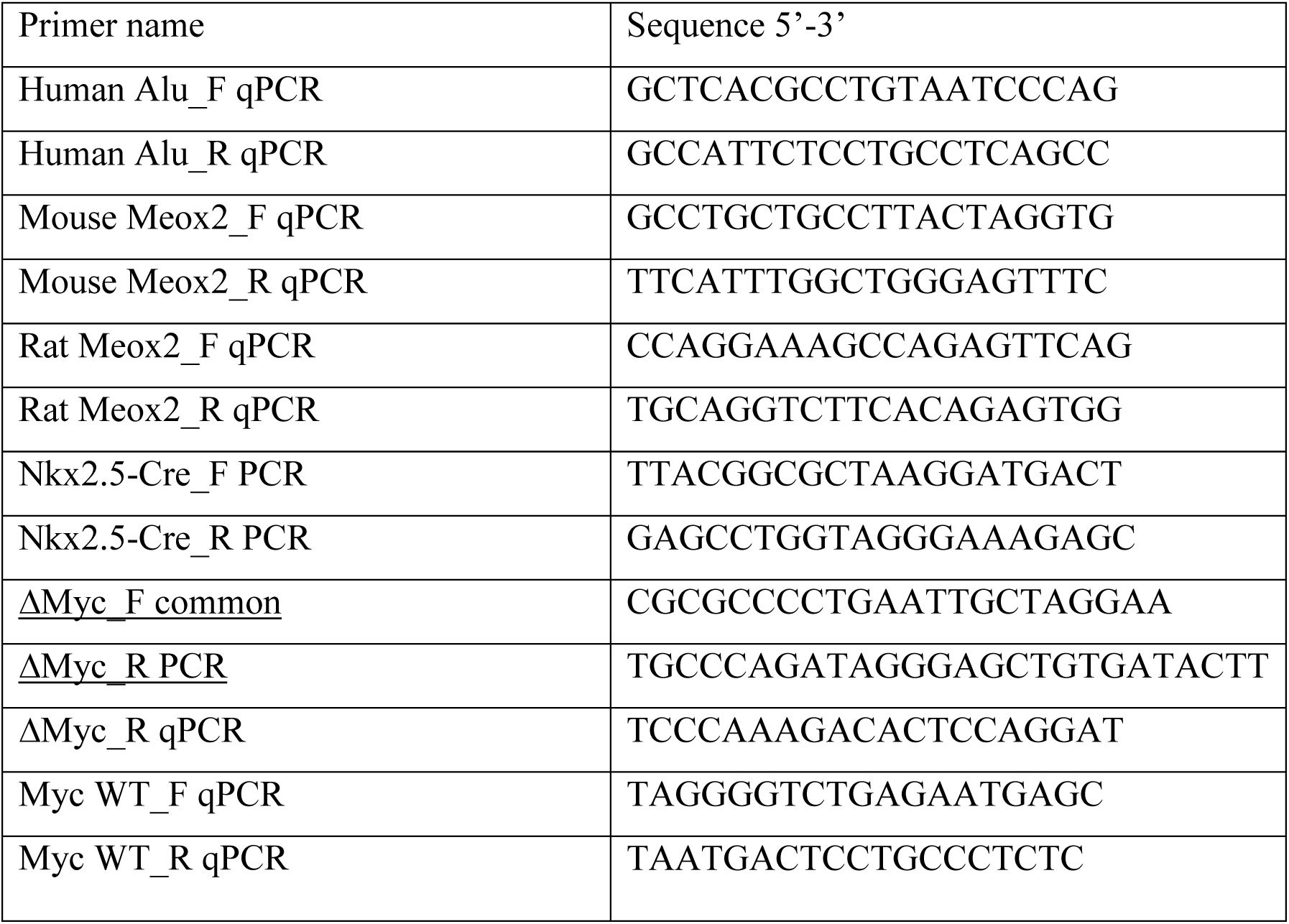
Primer list.

## QUANTIFICATION AND STATISTICAL ANALYSIS

### MYC protein quantification

The expression level of MYC protein on *Myc^+/+^*, *Myc^+/-^* and *Myc^-/-^* cell lines was quantified using a custom Fiji macro (Myc 2D) developed in-house by the Imaging platform at CIMA Universidad de Navarra. A total number of >350 cells were analyzed in each condition.

### Human cell counting in chimeric embryos

For TdTomato human cell quantification embryos cultured *in vitro*, fluorescent images of fixed embryos stained with nuclear Hoechst 33342 (Thermo Scientific, #H21492), with or without Anti-Human Nuclear antigen (HuN) staining (1:200; Thermo scientific, #MA5-33098), were acquired in Z-stack mode. Individual human cells identified by TdTomato^+^ or HuN^+^ signal were counted in all recorded slides with the use of the manual “Count” tool of Fiji software.

### Immunohistochemistry-based chimerism quantification

In rat-mouse heart complemented chimeras selected for histological analysis, chimerism was determined by quantifying the contribution of GFP^+^ cells in representative tissue sections stained for GFP and Hoechst. Images were analyzed using a custom Fiji macro developed at the CIMA Imaging Platform. Nuclei were identified based on Hoechst staining and classified as GFP^+^ or GFP^-^ according to GFP fluorescence intensity. The percentage of GFP^+^ cells was calculated relative to the total number of cells detected in each image. Rat cell contribution to cardiomyocytes was quantified by manually counting αACTININ^+^ nuclei that were also GFP^+^ using the manual “Count” tool in Fiji. The percentage of GFP^+^ nuclei was calculated relative to the total number of αACTININ^+^ nuclei. A minimum of 600 nuclei were counted per sample.

### Statistical analysis

Data are expressed as mean ± standard error of the mean (SEM) based on pooled data of independent experiments or samples, as indicated by the n in the figure legends. Data normality was determined using the Kolmogorov–Smirnov test. Comparisons between two groups were performed using a two-tailed Student’s t-test or Mann-Whitney U-test. Comparisons involving more than two groups were performed using a one-way ANOVA or the Kruskal-Wallis test, followed by the appropriate multiple-comparisons test. Co-culture experiments were analyzed using repeated-measures one-way ANOVA or the Friedman test, followed by the appropriate multiple-comparisons test. Observed and expected frequencies were compared using the chi-square test. In all cases significance level was set at α<0.05.

---

**Figure S1:**
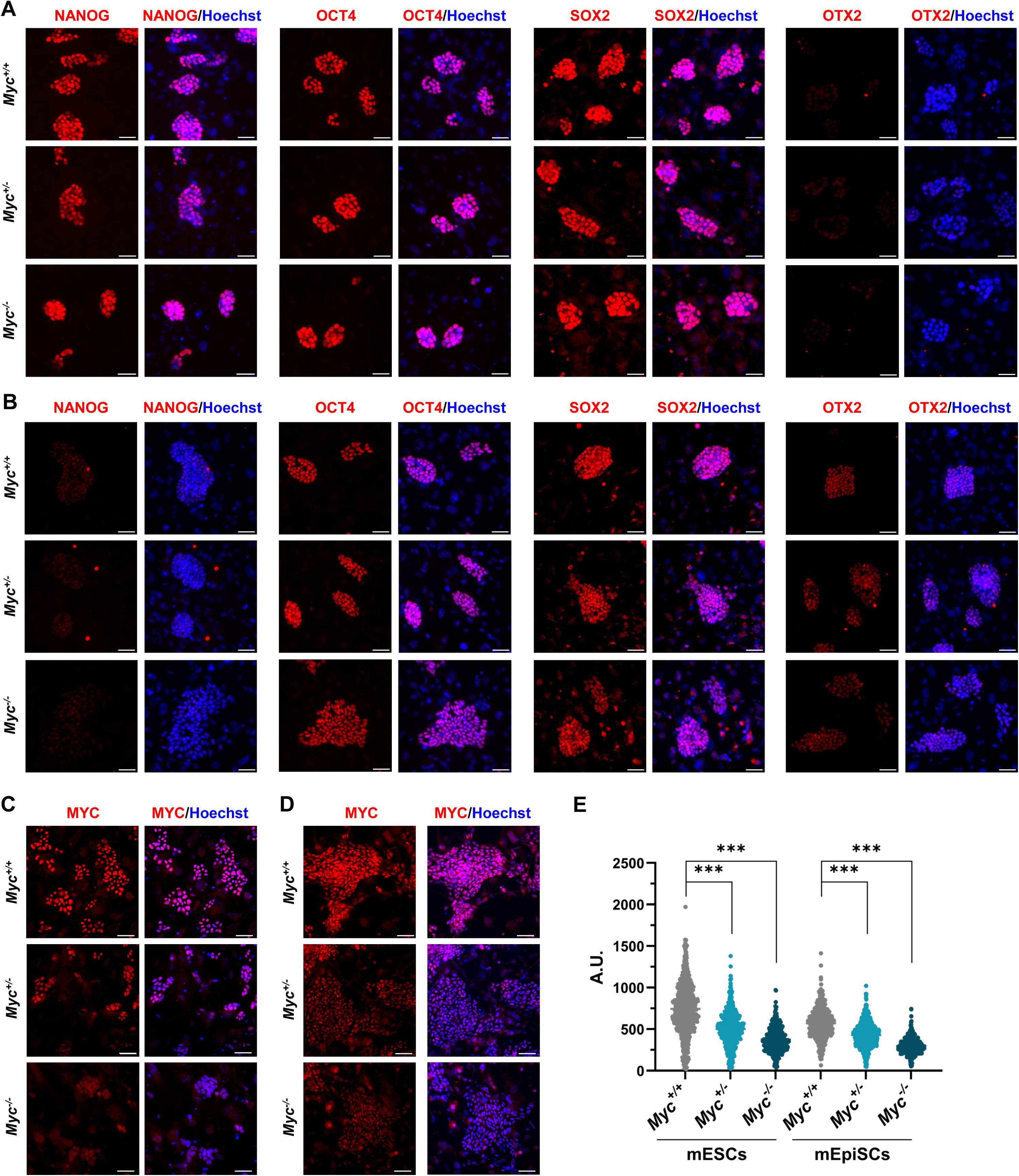
Characterization of *Myc^+/+^*, *Myc^+/-^* and *Myc^-/-^* mESCs and mEpiSCs. **A., B.** Representative immunofluorescence staining of NANOG, OCT4, SOX2, and OTX2 (in red) in *Myc^+/+^*, *Myc^+/-^*, and *Myc^-/-^*(**A)** mESCs and (**B)** mEpiSCs. **C., D.** Representative immunofluorescence staining of MYC (in red) in *Myc^+/+^*, *Myc^+/-^*, and *Myc^-/-^* (**C)** mESCs and (**D)** mEpiSCs. In all cases, nuclei are counterstained with Hoechst (in blue). Scale bar: 50 μm. **E**. Quantification of MYC expression in *Myc^+/+^*, *Myc^+/-^*, and *Myc^-/-^* mESCs and mEpiSCs. A.U.: arbitrary units. Data are shown as mean ± SEM. *** p value <0.001.

## Notes

### Competing Interest Statement

The authors have declared no competing interest.

